# Trade-offs between sexual and clonal reproduction differ within versus among populations

**DOI:** 10.64898/2026.11.26.769397

**Authors:** Marc T. J. Johnson, Narindra Persaud, Mia N. Akbar

## Abstract

Plants exhibit large variation in reproductive strategies, from obligately sexual to exclusively asexual. Clonal vegetative reproduction is common among plants, and despite theory assuming that trade-offs exist between sexual and clonal reproduction, empirical demonstrations of trade-offs remain elusive. Here we examined whether the strength of genotypic trade-offs in white clover (*Trifolium repens*) depends on spatial scale of sampling, and the environmental factors that favour sexual versus clonal reproduction. We quantified genetic variation and tested for trade-offs within and among populations from North America. Within a population, we grew up to 5 clonal replicates from each of 38 genotypes collected from a population in southern Canada. Among populations, we grew up to 5 clonal replicates from each of 46 populations, collected from a 21° transect from southern USA to northern Canada. All plants were randomized in a single growth chamber and grown for 12 weeks while keeping resource availability constant. From each plant, we measured investment in sexual reproduction as the number of inflorescences, and investment in clonal reproduction as the number of stolons, total stolon length and leaf area. We also extracted multiple environmental variables from each population. There was substantial genetic variation for all traits at both spatial scales, but genetic variation was always greater among populations. At the within population scale, the number of inflorescences was positively genetically correlated with the number of stolons and leaf area. Among populations, the number of inflorescences was negatively genetically correlated with both stolon length and leaf area. Colder, drier, high-latitude sites were associated with increased clonality. Our results show that the strength and direction of genotypic trade-offs differs within versus among populations, with trade-offs only being apparent at the largest scale among populations. These results provide insight into when and how trade-offs evolve between sexual and clonal plant reproductive strategies.

## Introduction

Many plant species reproduce sexually through seeds, asexually via clonal vegetative reproduction, or they exhibit a mixture of sexual and vegetative reproduction. Sexual reproduction involves meiosis that results in genetically variable gametes, and fertilization whereby male and female gametes form a zygote that develops into a seed or sporophyte [1, 2]. Clonal vegetative reproduction (hereafter “clonal reproduction”) is a specific form of asexual reproduction that results in genetically identical plants (genets) when new shoots (ramets) grow from roots, stolons, rhizomes, tubers, bulbils and other vegetative reproductive organs [3–5]. While many plant species reproduce exclusively via sexual reproduction, others primarily reproduce clonally via vegetative growth, or a mixture of sexual and clonal reproduction [3, 4], suggesting there are distinct advantages of both sexual and clonal reproduction. Although life-history theory predicts that allocation to sexual and clonal reproduction should exhibit trade-offs [6–8], detecting them has been difficult. Resolving this paradox could help to explain the evolution of diverse plant reproductive strategies in nature. Here we address this problem by testing whether the expression of trade-offs depends on the spatial and biological scale of sampling within versus among populations, and whether specific environmental features favour increased investment in sexual versus clonal reproduction.

Sexual reproduction has many well-documented advantages. Meiosis combined with fertilization shuffles genes among genomes, changing the association of alleles within and between loci through segregation and recombination, respectively [9, 10]. This shuffling of the genetic deck allows selection to more effectively purge deleterious alleles and increase the frequency of beneficial alleles [9, 11–14], especially in populations of finite size [15–17]. Sexual reproduction is particularly important in variable environments [14], such as when a host is coevolving with a parasite [18–21], or in spatially heterogenous resource environments [22], because sex can produce some offspring with higher fitness in unpredictable environments. Despite the advantages of sex, producing flowers and seeds is energetically costly [23–26]. While many plants reproduce almost exclusively sexually either via outcrossing or selfing, such as *Impatiens* spp., *Aquilegia* spp., and *Brassica* spp., the costs of sexual reproduction may outweigh its benefits in some circumstances.

Genotypes reproducing via clonal growth may have a competitive advantage over sexually reproducing genotypes in some contexts. Classic theory on the evolution of sex predicts that asexual reproduction is favoured when the population growth rate of asexual genotypes is higher than that of sexual genotypes [13, 27]. While clonal vegetative reproduction is a specific form of asexual reproduction [5], the same basic principles can help us to understand when clonal growth might be favoured. Genotypes that invest more in clonal growth may outcompete those that invest more in sexual reproduction, especially in environments with intermediate disturbance, cold climates or aquatic environments [28–30]. Clonal growth may be especially advantageous in environments with low spatial and temporal heterogeneity, and in environments where mates are limited (e.g., few pollinators) [5]. Examples of plants that rely heavily on vegetative reproduction include many aquatic plants like duckweeds (*Lemna* spp.), water hyacinth (*Eichhornia* spp.), and swamp loosestrife (*Decodon verticillatus*) [5, 31]. But some terrestrial plants, like kudzu (*Pueraria montana*), sumac (*Rhus* spp.) and aspen (*Populus* spp.) also form large clonal stands.

Despite the predicted trade-off between sexual and clonal reproduction, as many as 80% of plant species exhibit both sexual and clonal reproduction in plant communities [3]. Strawberries are a famous example of such a mixed strategy [32], whereby plants produce flowers and seed-bearing fruits, but also spread vegetatively through horizontal runners known as stolons. A mixture of sexual and vegetative reproduction may provide plants with the best of all worlds [6], and in some cases clonal reproduction can increase sexual fitness [7]. Plants that reproduce sexually and vegetatively can produce variable offspring that may be advantageous in environments that vary in space and time, while allowing them to spread over an area to capture more resources locally and access more mates, all while averaging out reproduction over years [4].

Given the prevalence of mixed reproductive strategies, do we expect trade-offs between sexual vs clonal reproduction within a species? Genetic trade-offs have been surprisingly difficult to detect [4, 33–35], suggesting that they may be dependent on particular environmental features, or perhaps dependent on the spatial scale of sampling individuals within and among populations. One way to test the context dependency of trade-offs in sexual versus clonal reproduction would be to examine a plant that exhibits a mixed strategy of sexual and clonal reproduction, and quantify variation within populations, the unit of short-term evolutionary change. This could then be compared to variation among populations over a large spatial scale, which reflects variation that evolution has shaped over longer periods of time. The large spatial scale would also include more environmental variation that could have selected on alternative reproductive strategies, and would make it possible to detect the environmental factors that predict variation in sexual versus clonal reproduction. When trade-offs are not observed, it is important to assess whether the absence of a trade-off is caused by the relatively greater genetic variance in acquisition of resources than in their allocation [36, 37]. Such phenomena can result in positive correlations between traits expected to exhibit a trade-off, which could be caused by either adaptive (e.g., selection for multiple resource acquisition strategies that maximize reproduction in similar ways), or non-adaptive evolution (e.g., variance in genetic load that affects resource acquisition).

Here we examine potential trade-offs between sexual and clonal vegetative reproduction in white clover, a species that reproduces sexually via seeds and clonally via stolons. We first ask: 1) Is there genetic variation within or among populations in sexual and clonal reproduction? Establishing that traits are heritable is a necessary prerequisite for sexual and clonal reproductive traits to evolve. Next, we ask: 2) Is there a trade-off between sexual and clonal reproduction, and 3) does the strength and direction of trade-offs depend on the spatial scale of sampling individuals, from within single populations to variation among populations that vary greatly in environmental conditions? A genetic trade-off, as evidenced by a negative genetic correlation between investment in sexual versus clonal reproductive traits, may depend on having sufficiently large genetic variation and sufficiently strong divergent selection, which is most likely at large spatial scales among populations situated along environmental gradients. Therefore, we expect to see the strongest trade-offs at the largest possible scale among populations. Finally, we ask: 4) do gradients in latitude, temperature or precipitation predict investment in sexual and clonal reproduction? Answering these questions will allow us to understand the spatial and environmental contexts that influence variation in life-history traits, trade-offs between them, and the evolution of sexual, clonal and mixed strategies of reproduction.

## Methods

### Study system

*Trifolium repens* (white clover) is a perennial herbaceous plant native to Europe and introduced throughout much of the world. In North America, where our study was done, *T. repens* occurs from the humid subtropics to the subarctic, and it is only absent from the driest (deserts and dry grasslands) and coldest (tundra) regions of North America (https://www.gbif.org/species/5358748). White clover produces numerous flowers packed into dense inflorescences (Fig. 1A), and since flowers are self-incompatible, they can only produce seed when they receive pollen from a genetically distinct individual [38]. Plants are perennial and reproduce clonally via horizontal stems called stolons (Fig. 1B). Stolons allow genets to form clonal patches of many ramets that measure up to a meter in diameter (Fig. 1C) [38], with individual genets potentially persisting for many years.

**Fig. 1.**
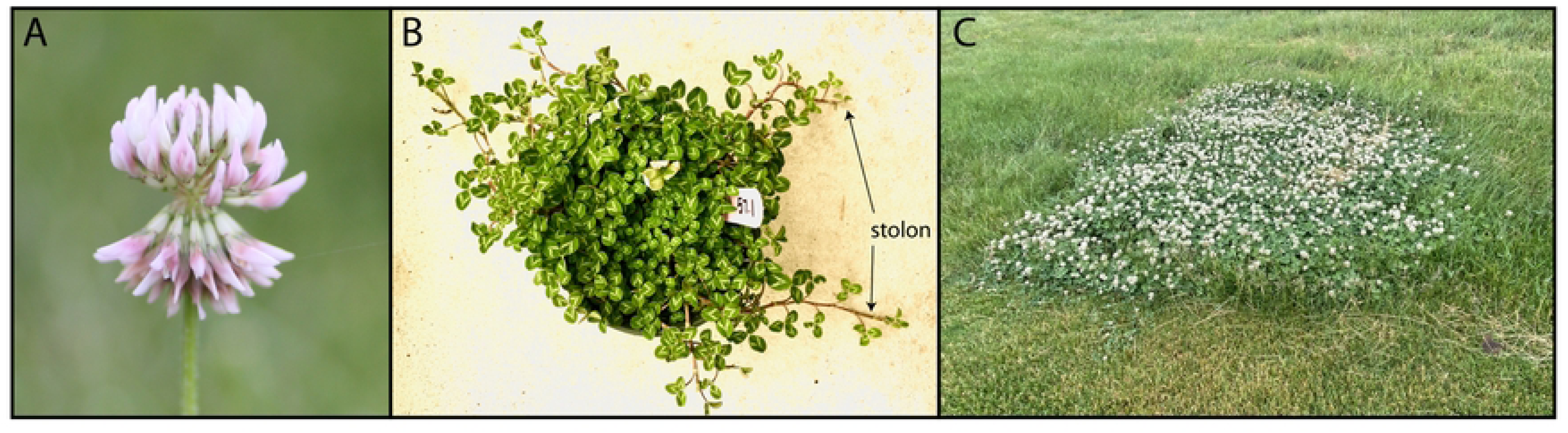
Examples of sexual and clonal reproduction in *Trifolium repens*. A) A single inflorescence containing multiple flowers. B) An experimental plant from a genotype that never flowered and produced some of the longest and greatest number of stolons. C) A natural clonal patch of *T. repens* profusely flowering. Photo credit: M. Johnson.

White clover provides an ideal system to study trade-offs between sexual and clonal reproduction because individuals exhibit both reproductive strategies and it is experimentally tractable. Plants grow low to the ground with leaves and inflorescences (Fig. 1A) coming off of horizontal stolons (Fig. 1B). In white clover, investment in sexual reproduction is best quantified in terms of the number of inflorescences or seed mass, which are highly correlated with one another (*r*_Pearson_ = 0.81; calculated from the data of [39]). Investment in clonal reproduction is best quantified as both the number of stolons and the total length of all stolons, since it is through stolon growth and multiplication that a white clover clone vegetatively spreads. Since leaves are borne along stolons, leaf area can also be used as an indirect measure of clonal spread, although it is also highly correlated with total plant biomass (r_Pearson_ = 0.97, [39]). Flowers, stolons and leaves are produced throughout the entire growing season, without any clear temporal separation between sexual and clonal reproduction. This means that any trade-off between investment in sexual reproduction (i.e., production of flowers and seeds) and clonal reproduction (i.e., production of stolons and leaves) likely results from an allocation trade-off from a common resource pool.

### Experimental procedures and design

Natural populations were sampled at two biologically relevant spatial scales within North America to explore how the strength of trade-offs may differ within versus among populations. At the local scale (hereafter “within population”), we grew plants from 38 maternal seed families collected from the University of Toronto Mississauga campus and adjacent Erindale Park (43.548°, -79.663°), which were originally used in two recent studies [40, 41]. We ensured that all plants sampled for seeds were a minimum of 3 m apart to avoid resampling clones. We previously showed that there is substantial genetic variation within *T. repens* populations at genomic [42, 43] and phenotypic levels, including in the populations studied here [40, 41].

At the largest scale (hereafter “among populations”), we grew plants from seed originating from 46 populations sampled along a 2500 km transect, spanning 21° latitude from southern Louisiana to northern Ontario (Fig. 2, Table S1). The seed for this project was originally collected for a separate study [39]. We selected a single germinated plant per population at random and cloned this plant genotype by taking stolon cuttings to create up to five replicate plants of each genotype per population; it was infeasible and unnecessary for the objectives of the study to grow multiple clones from every population. We chose to sample plants from multiple populations along a latitudinal gradient because it involves large gradients in temperature, day length and precipitation, which have been shown to be important agents of selection on reproductive traits in other systems [44–46], including investment in clonal reproduction [47].

**Fig. 2.**
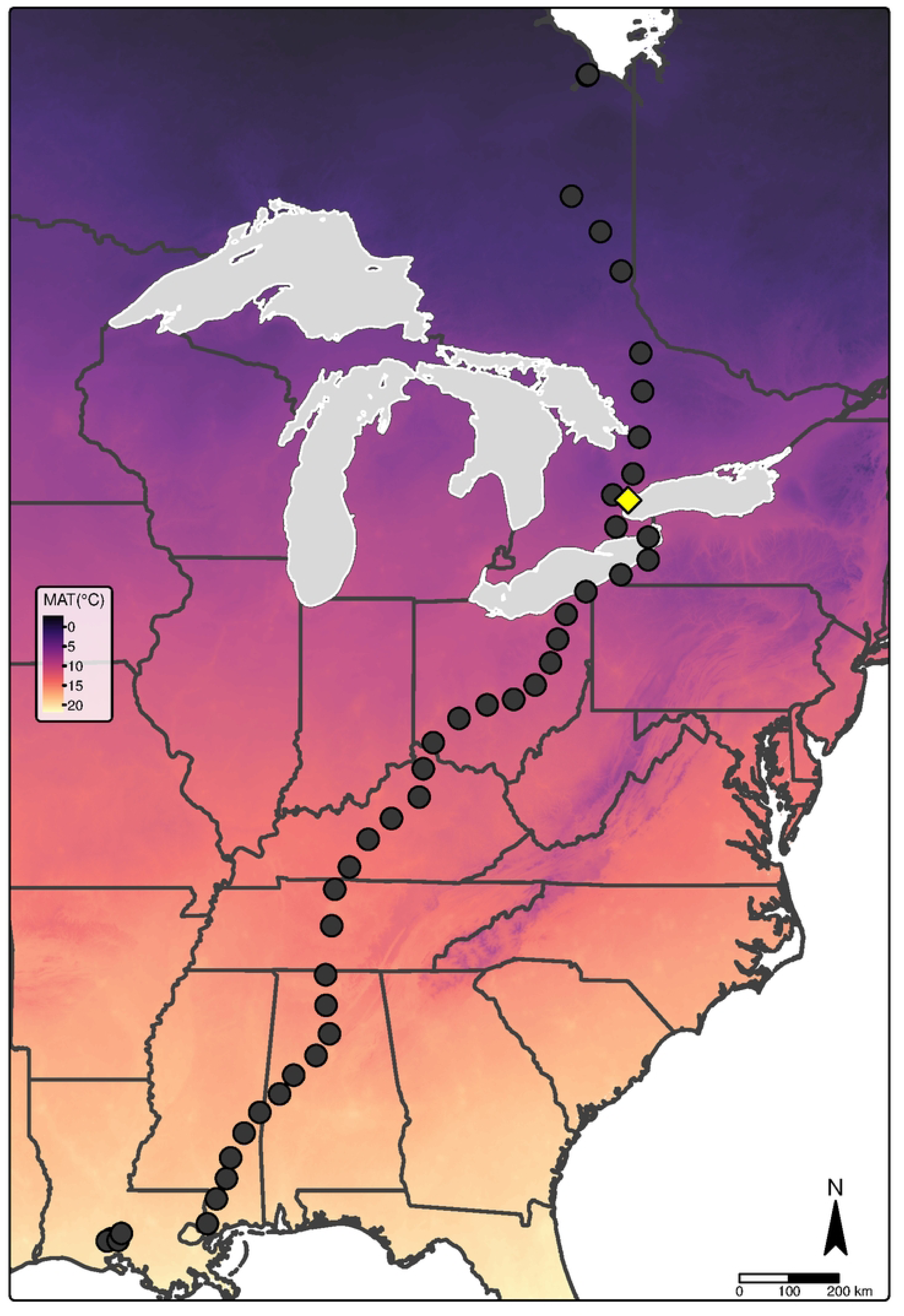
Map of sampling locations of genotypes used for the experiment. Each circle indicates where a single genotype was sampled from southern Louisiana to northern Ontario. The yellow diamond indicates Mississauga, Canada, where plants were sampled to quantify within population genetic variation. The map is coloured to show spatial variation in mean annual temperature.

We created multiple clonal replicate plants from each seed family to quantify genetic variation among genotypes and genetic covariation between traits at the within and among population levels. All seeds were scarified using 200 grit sandpaper and a single seed was germinated per family in 500 mL round pots containing soil (Pro-Mix LP15, Premier Tech, Rivière-du-Loup, Canada). Following germination, four pellets of Nutricote Total (N:P:K, 14:13:13, Arysta, New York, NY, USA) slow-release fertilizer were placed in each pot, and plants were grown in a Conviron MTPS (Conviron, Winnipeg, Canada) walk-in growth chamber for the duration of the experiment. Growing conditions were set to 20°C:18°C (day:night) and 200 µmolm^-2^s^-1^ of light set to a 16:8h light:dark cycle. All plants were completely randomized in the chamber. After 8 weeks of growth, clonal cuttings were taken and rerooted in the same sized pots. These clonal cuttings allowed us to replicate genotypes. We made clonal replicates by cutting stolons into 2-5 cm lengths and planting them individually in their own 500 mL pots and Pro-Mix LP15 soil. Six pellets of Nutricote Total were added to each pot and plants were allowed to grow for 4 weeks in the same chamber and conditions following another round of randomizing their physical location in the chamber. At the within population scale, we obtained on average 4.7 replicate plants (range 1-5) from each of 38 genotypes for a total of 179 plants. At the continental scale among populations, we obtained on average 4.5 replicate plants (range 1-5) from each of 46 populations for a total of 207 plants.

After 12 weeks of growth following germination, all phenotypic traits were measured. Investment in sexual reproduction was quantified as the total number of inflorescences produced by an entire plant (genet) across all of its stolons (ramets). We could not pollinate flowers so we did not measure seed production, but as noted above the number of inflorescences and total seed mass of a plant are highly correlated (*r* = 0.81). Investment in clonal reproduction was quantified as the number of stolons >1cm long, the total length of stolons (cm) and total leaf area (cm^2^). As explained above (*see* Study system), the number and length of stolons are the primary mechanism through which plants spread clonally, and we previously showed that the lateral spread of plants is highly correlated with total leaf area (r_Pearson_ = 0.97, [41]).

### Statistical analyses

We quantified genetic variation and covariation at the within population and among population scales separately. Genetic variation for phenotypic traits was quantified using three statistics: clonal genetic variance (V_genotype_), broad-sense heritability (V_genotype_/V_total_), and coefficient of genetic variation (CV_g_ = V_genotype_^0.5^/mean). These statistics are appropriate to quantify genetic variation for clonal genotypes [48, 49], and while heritability is most often used as a statistic to measure the evolvability of traits within populations, it can also be used to quantify the proportion of phenotypic variation among populations due to plant genotypic variation. We tested whether V_genotype_ = 0 by treating genotype as a random effect and using a log-likelihood ratio test, with the *p*-value calculated according to a one-sided χ^2^ value since genetic variance cannot be less than 0 [50, p. 44]. We used the number of nodes and stolon length of the initial cuttings as covariates, but removed them when they had no clear effect (*p* > 0.1) on the focal trait. In performing statistical hypothesis tests of whether V_g_ = 0, we tested whether the residuals exhibited homogeneity of variance and were normal, and explored transformations when they were not (Table S2). However, all statistics quantifying genetic variation are reported on untransformed data as recommended by Houle [49]. All analyses of genetic variation were performed using *lme4* version 1.1.37, *lmerTest* version 3.1.3 [51], and *car* version 3.1.3 [52] in the R programming environment (version 4.5.0) [53]. We used *dplyr* version 1.1.4 [54], *ggplot2* version 3.5.2 [55], *ggeffects* version 2.30 [56], *cowplot* version 1.1.3 [57], *terra* 1.8.5 version 1.0.21 [58], *rnaturalearth* version 1.0.1 [59], *raster* version 3.6-32 [60] and *tmap* version 4.1 [61] for data manipulation and visualizations.

We tested for equality of genetic variances (V_g_) among populations versus within populations. The equality of genetic variance was calculated as Fisher’s variance ratio test with the numerator and denominator degree-of-freedom equal to the sample size at each scale minus 1 (N_among_-1, N_within_-1) [62, p 187]. The ratio was then fit to an *F*-distribution with *p*-values calculated in R as a 2-tailed test.

We tested for trade-offs by taking the genotypic breeding values for each trait measured as the best linear unbiased predictors. We accounted for the length of the stolon and number of nodes from the initial cuttings when they explained substantial variation (*p* < 0.1). We then performed pairwise genetic correlations individually between traits related to investment in sexual reproduction (number of inflorescences) and clonal growth (number of stolons, stolon length, total leaf area) using *corrplot* version 0.95 [63]. These correlations were calculated separately within the University of Toronto Mississauga (UTM) population and among populations at the continental scale.

To address the potential that genetic variance in traits associated with acquisition of resources may influence our ability to detect trade-offs, we performed additional linear models to test for a trade-off between investment in sexual reproduction (i.e., number of inflorescences) and investment in clonal reproduction (i.e., number and length of stolons), using total leaf area as a covariate since leaf area is genotypically correlated with total plant biomass [41].

Finally, we examined whether environmental variation among populations predicted investment in sexual and vegetative reproduction. We downloaded historical (1991-2020) mean annual temperature and mean annual precipitation from *climateNA* version 7.50 on June 10^th^, 2025 [64], and average monthly temperatures from WorldClim version 2.1 using the *geodata* version 0.6-2 on May 22, 2026 [65, 66]. Annual temperatures were preferred over seasonal temperatures since temperature fluctuations throughout the year may select on *T. repens* [67–71] and annual temperature is also correlated with both summer (*r* = 0.995) and winter (*r* = 0.998) mean temperatures across our study sites. Specifically, we tested how latitude, mean annual temperature, and mean annual precipitation predicted each of our sexual and vegetative measures of reproduction. Because the environmental variables were all highly correlated (*r* ≥ 0.96), we performed each pairwise regression separately, as opposed to using a multiple regression or reduced axis regression (e.g., PCA). We examined whether our results were sensitive to multiple testing using a sequential Bonferroni [72].

## Results

### Genetic variation within and among populations for sexual and vegetative reproductive traits

There was substantial genetic variation within and among populations for all sexual and clonal reproductive traits (Table 1). Within a population, heritability (*H*^2^) was 0.40 for the number of inflorescences, and ranged from 0.24 (leaf area) to 0.51 (stolon length) for clonal reproductive traits. CV_g_ and V_g_ were similarly large, and the *p*-value for the random effect of genotype was <0.001 for all traits.

**Table 1.** Trait means, range, genetic variance, broad-sense heritability, and the coefficient of genetic variation (%) for sexual and vegetative traits calculated separately among populations sampled along a latitudinal gradient and among genotypes sampled within a population. Linear mixed effects models were fit as described in the Methods. Statistical significance was tested using likelihood ratio tests fit to a one-sided χ^2^ test. Number of nodes and initial stolon length were included as covariates when substantial variation was explained (p < 0.1) and variable transformations were performed to assess statistical significance where appropriate (see Table S2).

|  | Trait | Mean (range: min – max) | V<sub>G</sub> | *H*<sup>2</sup> | CV<sub>G</sub> | χ<sup>2</sup> | *p* |
|---|---|---|---|---|---|---|---|
| Within population (UTM) |  |  |  |  |  |  |  |
|  | # inflorescences | 61.99 (34.75-99.97) | 181.50 | 0.40 | 21.73 | 30.62 | < 0.001 |
|  | # stolons | 31.05 (19.29-44.95) | 31.51 | 0.36 | 18.08 | 32.26 | < 0.001 |
|  | stolon length | 366.05 (219.08-590.17) | 10095.42 | 0.51 | 27.45 | 63.52 | < 0.001 |
|  | leaf area | 199.21 (69.08-277.06) | 1147.15 | 0.24 | 17.00 | 19.83 | < 0.001 |
| Among populations (Continental) |  |  |  |  |  |  |  |
|  | # inflorescences | 45.61 (17.61-70.26) | 514.18 | 0.69 | 49.71 | 136.30 | < 0.001 |
|  | # stolons | 28.25 (18.13-46.38) | 67.30 | 0.64 | 29.04 | 116.88 | < 0.001 |
|  | stolon length | 346.38 (210.81-658.68) | 22992.57 | 0.75 | 43.78 | 161.75 | < 0.001 |
|  | leaf area | 231.68 (146.18-389.97) | 3099.41 | 0.42 | 25.12 | 56.25 | < 0.001 |

The proportion of phenotypic variation in sexual and clonal reproductive traits explained by genetic variation among populations was consistently higher than the variation explained within a population (Table 1). For example, *H*^2^ among populations for the number of inflorescences was 0.69, which was 73% higher than *H*^2^ for this trait within a population. *H*^2^ among populations for clonal reproduction ranged from 0.42 (leaf area) to 0.75 (stolon length), and was on average 64% higher among populations than within a population. Similarly, CV_g_ and V_g_ for all traits measured among populations were on average 64% and 150% higher than within population estimates, respectively. The variance ratio test showed that for all traits, the genotypic variance was significantly greater among populations than within populations (*p* < 10^-6^, Table S4). Our results show that there is substantial standing genetic variation for selection to act on, which could shape the evolution and covariation among sexual and clonal reproductive traits of white clover. *Genotypic trade-offs between sexual and clonal reproduction within and among populations* – The strength and direction of genotypic correlations between sexual and clonal reproductive traits varied with spatial scale. No trade-off was found within a population, but instead the number of inflorescences was significantly positively genetically correlated with the number of stolons and leaf area, and non-significantly positively correlated with stolon length (Fig. 3, Table 2, Table S3). These associations remained between inflorescences and the number of stolons even when total leaf area was included as a covariate, indicating that the positive genotypic association between sexual and clonal reproduction was not simply caused by variation in plant size (Fig. S1).

**Fig. 3.**
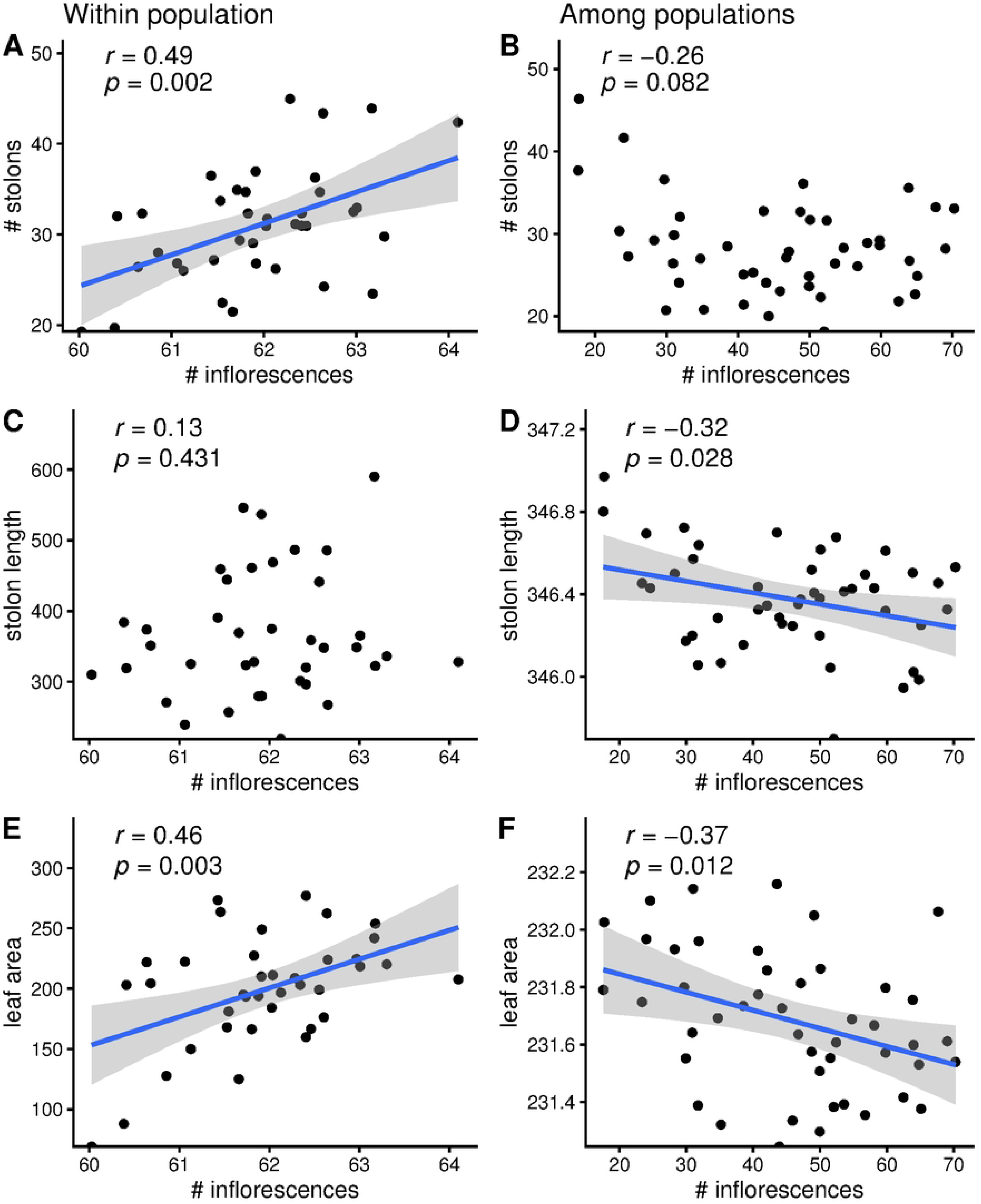
Genetic correlations between investments in sexual and clonal reproduction within (A, C, E) and among populations (B, D, F). Investment in sexual reproduction was quantified as the number of inflorescences. Investment in clonal reproduction was quantified as number of stolons, total stolon length, and total leaf area. We report the Pearson product-moment correlation coefficients and associated *p*-values. When *p* < 0.05 we also show the line of best fit and the 95% confidence interval.

**Table 2.** Genetic correlations (Pearson product-moment correlation coefficients) of BLUPs calculated separately within a single population (upper triangle) and among populations (lower triangle). BLUPs were extracted from the mixed effects models used in Table 1 as described in the Materials and Methods. Statistical significance was assessed using the *corrplot* package individually for each pairwise comparison (t-test). The genetic correlations between sexual and clonal reproduction are in grey. Exact *p*-values are shown in Table S3 and results from a sequential Bonferroni correction are mentioned in the main text.

|  | # Inflorescences | # Stolons | Stolon length | Leaf area |
|---|---|---|---|---|
| # Inflorescences | — | 0.49** | 0.13<sup>ns</sup> | 0.46** |
| # Stolons | -0.26<sup>ns</sup> | — | 0.61*** | 0.45** |
| Stolon length | -0.32* | 0.83*** | — | 0.16<sup>ns</sup> |
| Leaf area | -0.37* | 0.59*** | 0.59*** | — |

\* *p* < 0.05, \*\* *p* < 0.01, \*\*\* *p* < 0.001, <sup>ns</sup> *p* > 0.05

Among populations we detected trade-offs between investment in sexual and clonal reproductive traits. Specifically, the number of inflorescences was negatively genotypically correlated with both stolon length and leaf area, and non-significantly correlated with the number of stolons (Fig. 3, Table 2). These results were largely unchanged when a sequential Bonferroni was applied to account for multiple tests; the relationship between inflorescences and stolon length became narrowly non-significant (Table S3). The negative relationship between the number of inflorescences and stolon length remained negative but was non-significant when total leaf area was included as a covariate. This change in the strength of the relationship reflects the fact that clonal lateral spread is achieved through greater stolon growth, and lateral spread is highly correlated with total leaf area (r_Pearson_ = 0.97, [41]).

### Environmental predictors of sexual and clonal reproduction

Environmental variation at the continental scale predicted genetic variation among populations in clonal but not sexual reproductive traits. Increasing latitude, decreasing temperatures, and decreasing precipitation were all strongly genetically associated with increased investments in the number and length of stolons (Fig. 4). The effects of latitude, temperature, and precipitation on leaf area were qualitatively similar, but not statistically significant (Fig. 4). Environmental variation did not predict genetic variation among populations in the number of inflorescences or leaf area. Results were unchanged when a sequential Bonferroni correction was applied.

**Fig. 4.**
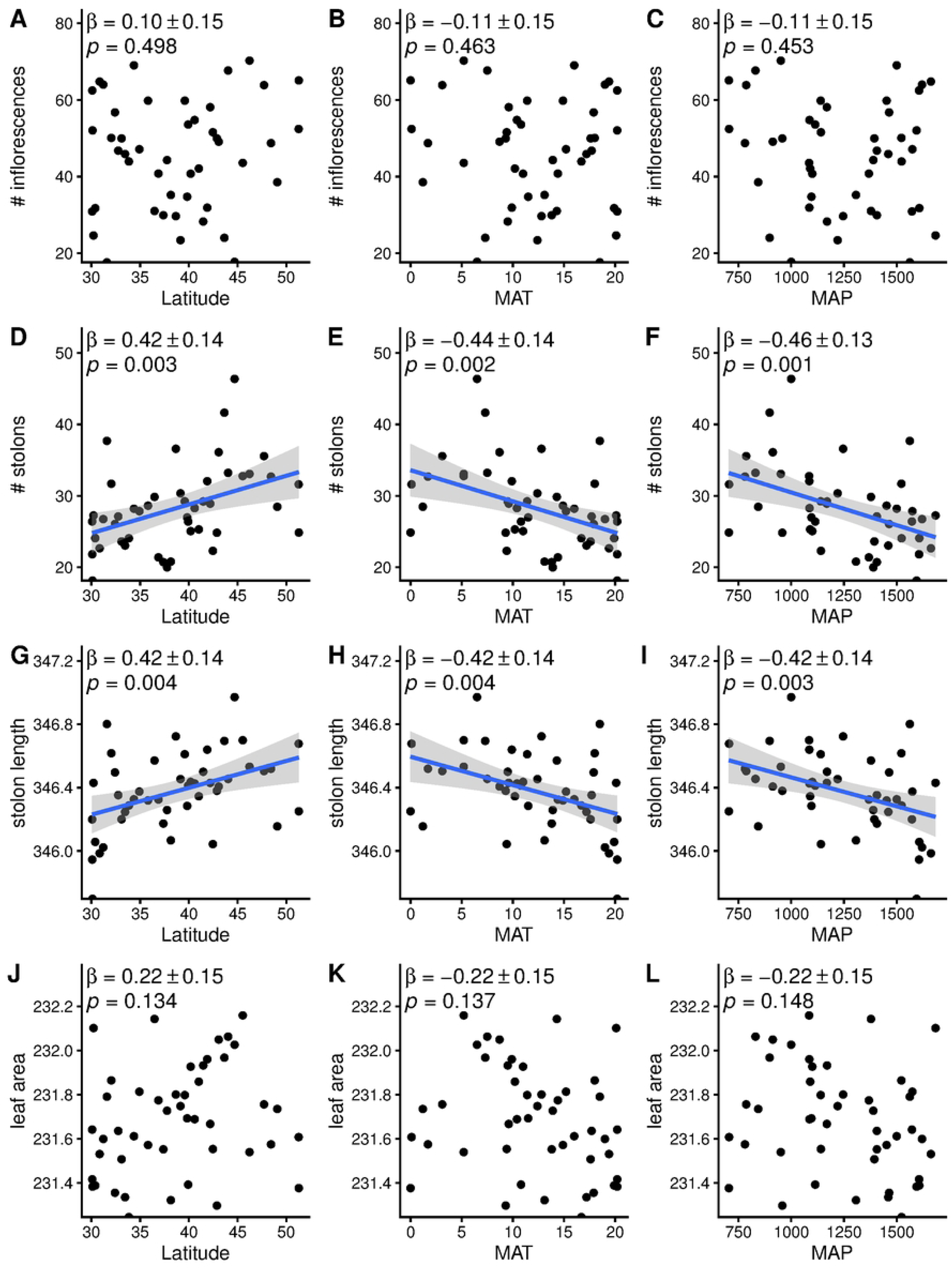
Relationship between either sexual (A-C) or clonal reproduction (D-L) and climatic variables associated with each population where genotypes were sampled. Investment in sexual reproduction was quantified as the number of inflorescences (A-C), whereas investment in clonal reproduction was quantified as the number of stolons (D-F), total stolon length (G-I), and total leaf area (J-L). Climate predictor variables included latitude as a surrogate for day length (A, D, G, J), mean annual temperature (MAT) (B, E, H, K), and mean annual precipitation (MAP) (C, F, I, L). Each point is the best linear unbiased predictor of a single genotype for each phenotypic trait and the mean for associated climatic variables from the population where a genotype was originally sampled. We report the standardized slope (β) and *p*-value of each linear regression, with the best linear fit and 95% confidence intervals added when *p* < 0.05.

## Discussion

Our results show that trade-offs between sexual and clonal reproductive traits vary with spatial scale (within versus among populations), and at the largest spatial scale among populations are likely driven by environmental factors selecting for clonal reproduction. Several results support this conclusion and are most important to answering our research questions. As expected, there was substantially more genetic variation among populations than within a population, although the amount of genetic variation within a single population was still high. Genotypic trade-offs between sexual and clonal reproductive traits were only observed at the among population spatial scale. Surprisingly, the direction of genetic correlations between sexual and clonal reproductive traits completely reversed to be positively correlated within a local population. Latitude, temperature and precipitation were all strongly associated with among population variation in clonal reproduction, but did not predict investment in sexual reproduction. These contrasting patterns suggest that evolution of the trade-off between sexual and clonal reproduction may largely be driven by selection for increased clonal reproduction in colder, drier environments with short growing seasons, which could lead to resource allocation trade-offs with investments in sexual reproduction. Below we discuss these results in the context of how they inform our understanding of the evolution of plant reproductive strategies and their role in adaptation to variable environments.

### Genotypic trade-offs vary with spatial scale

Genotypic trade-offs were only observed at the largest spatial scale (among populations), across the North American continent. Our largest scale of analysis included plant genotypes sampled from populations that spanned a transect that ran the entire latitudinal range of white clover in eastern North America. It is at these large scales that we expect genetic variation to be the greatest, especially when there is strong isolation-by-distance or isolation-by-environment, such as those observed within *T. repens’* North American populations [34]. We also expect that the strength of divergent selection for alternative life-histories would be greatest at the largest spatial scale, since it is at this scale that the environmental variance will be greatest. We believe that it is this combination of greater genetic variation, and large differences in environmentally mediated divergent selection, which drives trade-offs to be evident among populations. This trade-off likely reflects the outcome of selection for local adaptation via alternative life-histories (see next paragraph). Consistent with this expectation, Eckert and Barrett [47] found that *D. verticillatus* populations reproduced via clonal reproduction at their northern range limit, whereas they typically reproduced sexually further south.

Our results support other recent evidence that white clover adapts to environmental gradients in both the native and introduced ranges via multiple genomic changes [34, 73, 74]. Work by Wright et al. [34] and Kuo et al. [73] shows that across a broad range of North American white clover populations, there is selection on genomic regions affecting flowering and vegetative growth, and that this selection is influenced by temperature and precipitation [75]. Our results, combined with previous research [34], suggest that colder climates favour evolution towards investment in clonal reproduction. While we did not find that any environmental variable predicted investment in plant sexual reproduction, recent field experiments show there is strong selection on sexual reproduction in warmer climates in the south of North America [34, 39]. An important caveat to this interpretation is that it was not possible for us to tease apart the effects of latitude, temperature or precipitation because they all strongly covaried along our transect of populations (*r* ≥ 0.96, for all pairwise correlations). It is likely they act simultaneously to favour clonal reproduction in northern populations, and sexual reproduction in southern populations.

Previous research in many plant species shows that investment in sexual versus clonal reproduction often depends on environmental conditions [3–5, 31]. Competition [76], precipitation [77], temperature [77], nutrients [33, 78], and season [33, 79] can all affect investment in clonal versus sexual reproduction. Common garden experiments using multiple populations collected from varying habitats have similarly found associations between the environment and reproductive strategy [34, 75, 78, 80]. Moreover, comparative analyses have identified broad factors among plant species that favour variation in the relative investment into sexual versus clonal reproduction [28–30]. For example, clonal reproduction is favoured in aquatic habitats, environments with low temperature, short growing seasons, high moisture, high nutrients, and at the edges of species’ ranges. Our results add to these previous studies by showing that within species, trade-offs depend on spatial scale across a species’ range. Whether this is a general phenomenon requires further investigation in other systems.

### When do we expect positive correlations between sexual and clonal reproduction?

The presence of a positive correlation between sexual and clonal reproduction naturally leads to the question: what evolutionary processes lead to such positive associations? This is especially important since existing mathematical theories predict a trade-off between sexual and clonal reproduction [6–8, 81]. Importantly, positive correlations have been reported in other systems [33, 34, 78]. For example, in the grass *Amphibromus scabrivalvis*, there were positive phenotypic and genetic correlations between allocation to seeds and corms [33].

Positive correlations frequently occur among traits that inherently trade-off when variation in the acquisition of resources among individuals is greater than the allocation of those resources [36, 37, 82]. In our experiment, all individuals were grown in a common environment with constant resources and environmental conditions, such that variation in the amount of resources available to individuals in their growing environment was minimal, and so external factors could not have elevated variance in resource acquisition among genotypes. However, if individuals genetically vary in their ability to acquire resources in a way that affects their overall ability to allocate them to different reproductive strategies, we might still expect a positive correlation [37]. An obvious scenario that can result in such variation is differences in the “genetic quality” of genotypes, in that some genotypes may harbour many beneficial alleles that increase resource acquisition (e.g., photosynthetic rate), whereas others harbour more deleterious alleles that negatively affect growth and reproduction [83]. Our analyses found that the positive genotypic correlation between investment in sexual reproduction and stolon number remained even when total leaf area was included as a covariate, which means that the positive correlation is not simply caused by genetic variation in acquisition traits that influence variation in plant size. Populations inherently contain variation in the abundance of deleterious alleles, and when there are sexually produced offspring, individuals will probabilistically vary in the relative abundance of beneficial and deleterious alleles that they inherit [84, 85]. We believe that it is this variation in genetic load that leads to such a positive correlation within populations.

An intriguing possibility is that variation in the abundance of deleterious alleles is influenced by the age of clonal lineages. Somatic mutations occur as plants grow [86–88]. Clonally reproducing individuals can accumulate somatic mutations, which are typically predicted to negatively influence the fitness of large or old clones that have undergone extensive somatic growth since most new non-neutral mutations are deleterious and somatic cell lineages are finite in size [5, 86]. The old clone effect may be reduced in our experiment because all of our plants were simultaneously started from seed. Even so, it is possible some seeds were derived from old clones that had accumulated deleterious mutations, whereas others were sampled from young clones. Testing this intriguing hypothesis would require identifying mutations, estimating their age, ancestry, and fitness effects among clones.

## Conclusions

Reproductive strategies are among the most important life-history traits influencing the adaptation of plants to their environment. While trade-offs between sexual and clonal reproduction have long been predicted or assumed to be common [5, 8, 81], their detection remains elusive. Moreover, despite an abundance of experimental and phenotypic analyses of trade-offs, tests for genetic trade-offs have been few despite their importance for understanding the evolution of traits and their adaptation to environmental change in space and time [5]. Our experiments show that genotypic trade-offs can depend on the spatial scale of analysis, with trade-offs being present among populations at large spatial scales, and absent within populations at a local scale. The strength of trade-offs increasing with spatial scale may be a general phenomenon that deserves further attention, and may help to resolve seemingly contradictory and confounding results from past studies. Our results also support the view that trade-offs between sexual and clonal reproduction may be a common way in which plants locally adapt to large environmental gradients across a species’ range.

## Acknowledgements

This project was made possible by the seed collections of Lucas Albano, James Santangelo, and Ken Thompson. Assistance in conducting the experiment was provided by Ella Martin, Nehal Naik, David Murray-Stoker, and Sarah Ahmad. Vera Velasco helped maintain the growth chambers in which the experiment was conducted.

## Supporting information

**Table S1.** Description of genotypes used in the experiment. **Table S2**. Description of variable transformations and covariates included in mixed effects models used to calculate heritability. **Table S3**. A matrix of *p*-values for significance testing of pairwise Pearson product-moment genetic correlations of genotype BLUPs calculated separately for each scale. **Table S4**. Fisher’s variance ratio test for equality of variances within versus among populations. **Figure S1.** Genotypic linear relationships between investment in clonal and sexual reproduction while controlling for variation in plant size within (A and C) and among (B and D) populations.

